# Ultra-Fast Signals during Spreading Depolarizations

**DOI:** 10.64898/2026.11.25.769146

**Authors:** Daria Vinokurova, Karina Tukhvatullina, Bulat Mingazov, Gulshat Zakirova, Evgeniya Kurmashova, Alexander Evstifeev, Roustem Khazipov, Azat Nasretdinov

**Author notes:** Correspondence: Roustem Khazipov.

## Abstract

Spreading depolarizations (SDs) are major pathophysiological events implicated in various brain diseases. Hallmarks of SD include a negative DC shift, reflecting near-complete neuronal depolarization, and the depression of cortical activity. Using microelectrode field potential recordings from the rat cortex, we found that, in contrast to the depression of activity in conventional AC frequency bands (0.5–1000 Hz), high-potassium-induced SDs were associated with increased local field potential power at ultra-fast frequencies (4–8 kHz), which we term the Ultra-Fast Signal (UFS). UFSs were time-locked to the SD-related DC shifts, although their peaks were delayed relative to those of the DC shifts. Furthermore, UFS magnitude and duration correlated with those of the DC shift, and UFSs exhibited vertical propagation profiles across cortical depth similar to DC shifts. During partial superficial SDs, UFSs were confined to the cortical layers recruited by the SD. UFSs were also prominent in SD clusters during isoelectric SDs, occurring against a background of suppressed AC activity. We propose that the UFS could serve as an additional SD marker that is particularly useful for detecting isoelectric SDs.

## Introduction

Spreading depolarization (SD) of Leão is a slowly propagating wave of near-complete neuronal and glial depolarization accompanied by electrical activity depression in the cortical gray matter ^1–6^. SDs contribute to the pathogenesis of several neurological disorders, including stroke, traumatic brain injury, subarachnoid hemorrhage, epilepsy, and migraine ^7–19^. As an electrophysiological graphoelement, SD displays a number of characteristic features, most prominently: (i) negative direct current (DC) shifts, and (ii) depression of ongoing electrical activity in conventional alternating current (AC)-EEG frequency bands (0.5-45Hz) ^20^. The electrogenesis of DC shifts involves complex mechanisms, including the activation of voltage-gated and calcium-activated ion channels, ligand-gated channels (primarily glutamate and GABA receptors), and electrogenic pumps ^3, 6, 7, 18^. Notably, although all ionic gradients are severely perturbed during SD, ionic driving forces are not fully eliminated, and the resulting transmembrane ion flow has been suggested to generate “ionic noise” during the DC shift ^18^.

Furthermore, transmembrane currents during SD drive water shift from the extracellular to the intracellular space, causing cytotoxic edema and shrinkage of the extracellular space ^21^. This reduction in extracellular volume consequently increases tissue electrical resistivity ^22–26^. In addition to transmembrane currents, the extracellular DC shift establishes a potential gradient that drives ionic currents between SD-invaded and non-invaded cortical regions, which may further contribute to ionic noise.

Alongside the DC shift, spreading depression of ongoing electrical activity is yet another hallmark of SD, historically discovered prior to the underlying depolarization wave itself ^1^. This depression results from sustained neuronal depolarization exceeding the threshold for action potential depolarization block, primarily due to inactivation of the voltage-gated sodium channels ^27^. Although neurons lose their ability firing action potentials during SD, calcium-overloaded axonal terminals continue to release neurotransmitters massively in an action potential-independent manner ^28^, accompanied by reversed glutamate uptake ^29^. However, the resulting overactivation of postsynaptic receptors occurs asynchronously, sustaining the DC shift yet without producing overt field potential fluctuations in the frequency domain typical of synaptic currents (1-100 Hz). Neuronal inactivation also leads to a suppression of all forms of neuronal network activity, manifested in depression of electrical activity in all AC-EEG frequency bands from 0.5 to 100 Hz, including delta, alpha, beta and gamma activities ^30^.

Nevertheless, activity depression is a less versatile SD marker than the DC shift. Specifically, during SD clusters, when background activity fails to recover between closely spaced waves, or in metabolically compromised peri-infarct tissue, isoelectric SDs occur against an already suppressed baseline ^8, 20, 31–33^. Moreover, partial superficial SDs can exhibit attenuated depression, or even paradoxical enhancement, of surface AC activity when depression of a superficial delta generator unmasks a deeper delta source, a phenotype also observed in aneurysmal subarachnoid hemorrhage (aSAH) patients ^30^. Further complexity arises from high-frequency oscillations occurring at SD onset, during the pre-SD excitation phase, or during sub-threshold excitation in partial SDs, when moderately depolarized neurons synchronize their firing into high-gamma oscillations ^30, 34–39^. Overall, while activity depression is a robust phenomenon, it is a less reliable diagnostic marker than the DC shift. Yet because DC-coupled recordings are frequently unavailable in clinical settings and remain prone to movement and electrode artifacts, reliable SD detection remains challenging.

All electrophysiological changes described above occur within the conventional neurophysiological spectrum below 1 kHz, which encompasses all classical forms of brain activity ^40^. To our knowledge, SD-associated changes in electrical activity within the ultra-fast frequency range above 1 kHz have not been previously investigated. To date, only rare examples of >1kHz brain signals have ever been reported, consisting of brief, transient bursts linked to interictal spikes in patients with epilepsy ^41^. Here, we demonstrate that SDs are characterized by a prominent, sustained (lasting tens of seconds) increase in extracellular potential power within the ultra-fast (4-8 kHz) frequency domain.

## Materials and methods

### Ethical approval

Animal care and procedures were in accordance with EU Directive 2010/63/ EU for animal experiments, and all animal-use protocols were reviewed and approved by the Local Ethical Committee of Kazan Federal University (#24/ 22.09.2020).

### Animal preparation

Experiments were designed, conducted, and reported in accordance with the ARRIVE guidelines. Wistar rats of both sexes, aged from 4 to 8 weeks, were used. Surgical preparation was performed under surgical-plane isoflurane anesthesia (4% for induction, 2% for maintenance; Aerrane, Baxter, UK). The skin and periosteum overlying both cerebral hemispheres and the cerebellum were removed. The neck muscles were detached from the occipital bone, and the wound margins were infiltrated with bupivacaine (0.25%) for local anesthesia. The skull surface was dried and coated with cyanoacrylate glue, and a metal head-fixation bar was secured along the sagittal suture using cyanoacrylate glue and dental cement (Meliodent, Heraeus Kulzer, Germany). Isoflurane was then gradually discontinued, and urethane (1.5 g/kg, i.p.; Sigma, USA) was administered to maintain surgical anesthesia. An adequate depth of anesthesia was verified throughout the experiment by the absence of spontaneous movement and a negative pedal withdrawal (toe-pinch) reflex. Finally, the animal was transferred to the recording setup, its head was stabilized via a ball joint, and body temperature was maintained at 37 °C using a feedback-controlled heating platform (TC-344B; Warner Instruments, Hamden, CT, USA). Two cranial windows (∼0.5 mm in diameter) were prepared. The first window was drilled over the primary somatosensory barrel cortex (S1; anteroposterior [AP] = −2.0 to −2.5 mm, mediolateral [ML] = 5.0–6.0 mm relative to bregma) for electrophysiological recordings. The second window was made over either the sensorimotor cortex (SM; AP = 0 mm, ML = 3.0–4.0 mm relative to bregma) or the primary visual cortex (V1; AP = 0 mm, ML = 3.0–5.0 mm relative to lambda) for SD induction, and was surrounded by a small well constructed from dental cement. The dura mater was carefully incised within both cranial windows. An Ag/AgCl wire electrode inserted into the cerebellum served as the ground/reference electrode.

### Electrophysiological recordings

Recordings of electrical activity including local field potentials (LFP) and multiple unit activity (MUA) were performed using a linear multichannel silicon probe with iridium electrodes: 413 μm^2^ surface area, 100 μm separation distance (А1х16-5-100-413-А16, Neuronexus Technologies, USA). The probe was inserted vertically into S1 cortex to a depth of 1.6–1.9 mm. The signals from intracortical electrodes were amplified, low-pass filtered at 9 kHz and digitized at 32 kHz using a DigitalLynx SX amplifier and Cheetah 6.3.2 software (Neuralynx, USA). Recordings were performed using full-band recordings or with the inverse filtering for signal reconstruction based on a hybrid AC/DC-divider filter ^42^. SDs were induced by KCl (0.5-1 M) application on SM/V1. After the successful SD induction confirmed by a characteristic DC potential shift, the KCl was immediately washed out three times with physiological saline. Intervals between successive KCl-induced SDs were at least 15 minutes. In a subset of experiments, KCl was left for 30-50 min to elicit clusters of SDs.

### Data analysis

Raw data were preprocessed using a custom-developed suite of programs in the Matlab environment. Positive polarity is graphed as up throughout all manuscript. The original DC signal was downsampled to 1kHz and then used to analyze the LFP signal. SD onset was identified as the peak of the second derivative (SD’’) of the 1 Hz low-pass filtered LFP signal during initial depolarization ^43^. Negative DC shift amplitude was measured relative to the pre-SD baseline (−60 to −30 s prior to SD onset), and the DC shift offset was defined as the return to this baseline potential during repolarization. DC shift duration and integral (area under the curve) were calculated between the onset and offset timestamps.

For the extracellular multiple unit spike detection, the original wide-band signal was filtered (250-4000Hz), and negative local peaks >4 standard deviations of the quietest 10s fragment in the control period were considered as spikes. To exclude noise during UFS, an adaptive threshold was used that tracked changes in LFP power in the 4-8 kHz range within 1-second time windows as described previously ^30^. MUA frequency was calculated in a sliding time window of 1 s duration with a 1 ms overlap.

AC spectral power (0.5–45 Hz) was calculated using direct multi-taper estimators (3 tapers, 1 Hz bandwidth, non-overlapping 1-s windows; Chronux toolbox, MATLAB). Power in the 4–8 kHz range was calculated similarly from raw 32 kHz data. To characterize UFS dynamics, mean spectral power in the 4–6 kHz band was analyzed against a pre-SD baseline threshold (mean + 3 SD during −60 to −30 s prior to SD onset). Events exceeding this threshold during SD were classified as UFSs, from which peak power (maximum value), duration (total suprathreshold time), and integral (area under the curve above threshold) were determined.

During analysis of the UFS depth profile, the earliest SD onset was determined across 16 recording channels at different cortical depth, and change in 4–6 kHz LFP power (ΔUFS total power) was calculated for each channel during 50-second time window after the earliest SD onset relatively baseline 4–6 kHz LFP power within a time window −60 to −10 s prior to the earliest SD onset.

### Statistical analysis

Statistical analysis was performed using the Matlab Statistics toolbox. Wilcoxon rank sum and signed-rank two-sided tests were used to assess the significance of differences between samples. Data were analyzed using a hierarchical linear mixed-effects model, accounting for the nested structure of SD events within animals and the repeated measurements across recording channels within each animal. The Spearman correlation coefficient (R) was used to measure the strength and direction of the linear relationship between two continuous variables. The level of significance was kept at p<0.05. Pooled data are presented as median, 25^th^ (Q1) and 75^th^ (Q3) percentiles (median, [Q1, Q3]), in the form of boxplots or violin plots.

## RESULTS

### Increase in ultra-fast power during Spreading Depolarization

Under control conditions, activity in the rat barrel cortex was organized in slow delta oscillations characterized by transitions between up and down states. Distant high-potassium (0.5-1M) application evoked SD manifested in a characteristic negative DC shift of −25.1 [−30.3, −19.7] mV lasting for 27 [20, 37] s (n=2244 recordings of 196 SDs from 11 animals) (Fig. 1A). These DC shifts were preceded by pre-SD excitation phase of low voltage fast activity characterized by suppression of slow oscillations and sharp increase in neuronal firing synchronized in gamma oscillations, followed by full suppression of network activity and neuronal firing through the time course of the DC shift (Fig. 1A). During DC shifts, extracellular field potential power was strongly depressed in all conventional frequency bands (0.5 Hz – 1 kHz; Fig. 1A,B), and network activity slowly recovered following SD. In sharp contrast to suppression of power in conventional frequency bands, we found that SDs are associated with an increase in ultra-fast signal most prominent in the ultra-fast frequency range of 4-6 kHz. This was evident in a thickening of the LFP trace bandpass filtered between 4 and 8 kHz, and an increase in the LFP power in the ultra-fast range (Fig. 1A,B). Of note, the ultra-fast LFP fluctuations were irregular and power spectrum analysis did not reveal any predominant frequency within the ultra-fast frequency range (Fig. 1A,B). Therefore, we refer to the increase in ultra-fast LFP power during SD as to ultra-fast frequency signal (UFS) rather than to ultra-fast frequency oscillations (UFO), which is characterized by regular LFP oscillations and elevated signal power at specific narrowband frequency within the ultra-fast frequency range (as in ^41, 44^. UFSs during SD attained maximal values of 126 [111, 162] % in 4-6 kHz LFP power lasting for 56 [35, 87] s (Fig. 1C).

**Figure 1.**
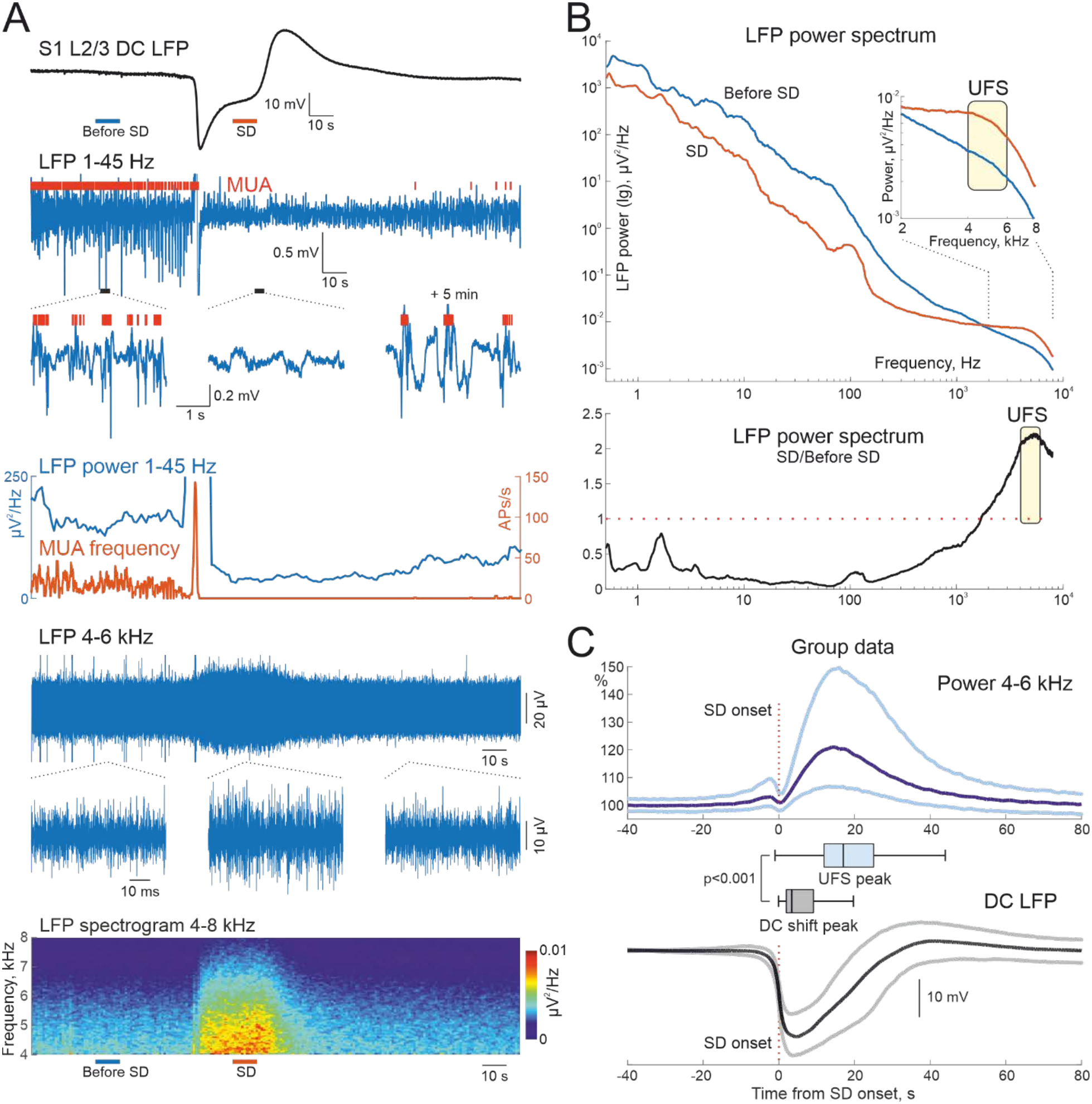
Ultra-fast signal during Spreading Depolarization. A) LFP recordings of SD from L2/3 of the rat barrel cortex. From top to bottom: 1) LFP recording in DC mode, 2) the same LFP fragment filtered in the 1-45 Hz range; the insets below show small fragments before SD, during SD, and 5 minutes afterward, on an expanded time scale. Vertical red ticks indicate spike times (multiple unit activity, MUA); 3) combined plot showing the dynamics of LFP power in the 1-45 Hz range (blue) and MUA frequency (red); 4) LFP filtered in the 4-6 kHz range, showing a UFS episode during SD; below, three highlighted fragments (before SD, during SD, and after SD) on an expanded time scale; 5) the corresponding LFP spectrogram in the 4–8 kHz range. Note that SD is associated with a negative DC-shift, depression of activity in delta-band, transient increase in gamma power along with a MUA burst during the pre-SD excitation phase followed by depression of gamma power and MUA during SD, and an increase in ultra-fast power during SD. B) Top: examples of LFP power spectra calculated for 10-second segments before SD and during SD (indicated in panel A). The inset shows a fragment of the spectrum in the 2-8 kHz range. The 4-6 kHz frequency range used to calculate mean UFS power is highlighted in beige. The X and Y axes are shown on a logarithmic scale. Bottom: ratio of the spectrum during SD to the spectrum before SD. The 4-6 kHz frequency range used to calculate mean UFS power is highlighted in beige. Note an increase in UFS power in counterpoint to depression of activity in the frequency bands <1 kHz. C) Group data for all animals. Top: Median (thick blue trace) [25^th^-75th percentiles] (light blue traces) of LFP 4-6 kHz power. Bottom: Median (thick black trace) [25^th^-75th percentiles] (gray traces) of DC LFP. Averaging was performed relative to SD onset time (vertical red dashed line). For LFP averaging, the mean pre-SD level was subtracted. Boxplots show the position of the UFS peak and the negative LFP peak (blue and black, respectively, Wilcoxon rank sum test, p<0.001; n=2244 recordings of 196 SDs from 11 animals).

Although UFSs were tightly linked to the DC shifts, their dynamics was slightly delayed from the DC shifts, with the UFS peak delayed from the DC shift maximum by 10.1 [6.4, 15.8] s (Fig. 1C).

### UFS correlates with the magnitude and duration of the DC shift

Both UFSs and SDs exhibited variability in their magnitude and duration among the animals, among different SDs within the SD clusters in the same animal, and at different cortical depth. As illustrated by four SD examples from one animal, SDs with the DC shifts of larger amplitude and longer duration were typically associated with the larger and longer lasting UFSs (Fig. 2A). Correlation between the DC shifts and UFSs was also evident at the group level, as illustrated by the raster plots of 2244 recordings of 196 SDs recorded from 11 animals at different cortical depths, ranged by DC shift duration during SD (Fig. 2B). While UFSs occurred during vast majority of SDs (83%, 1854 of 2244), in a small part of SDs (17%, 390 of 2244) change in ultra-fast power did not reach the significance threshold. UFS-lacking SDs were most typical of SDs with short DC-shift duration (Fig. 2A, right SD example). Along with these observations, UFS duration depended on the DC shift duration (Spearman’s R 0.52 [0.41, 0.55] at the group level) (Fig. 2C, top panel, data are shown for 1 animal). UFS amplitude also correlated with the DC shift amplitude, this relation was weaker than that of durations (Spearman’s R 0.32 [0.25, 0.33]) (Fig. 2C, middle panel). We also calculated total UFS integral, which, as expected, showed the correlation with the integral of the DC shifts (Spearman’s R 0.47 [0.43, 0.50]). (Fig. 2C, bottom panel). However, as mentioned above, the dynamics of UFSs was delayed relatively DC shifts.

**Figure 2.**
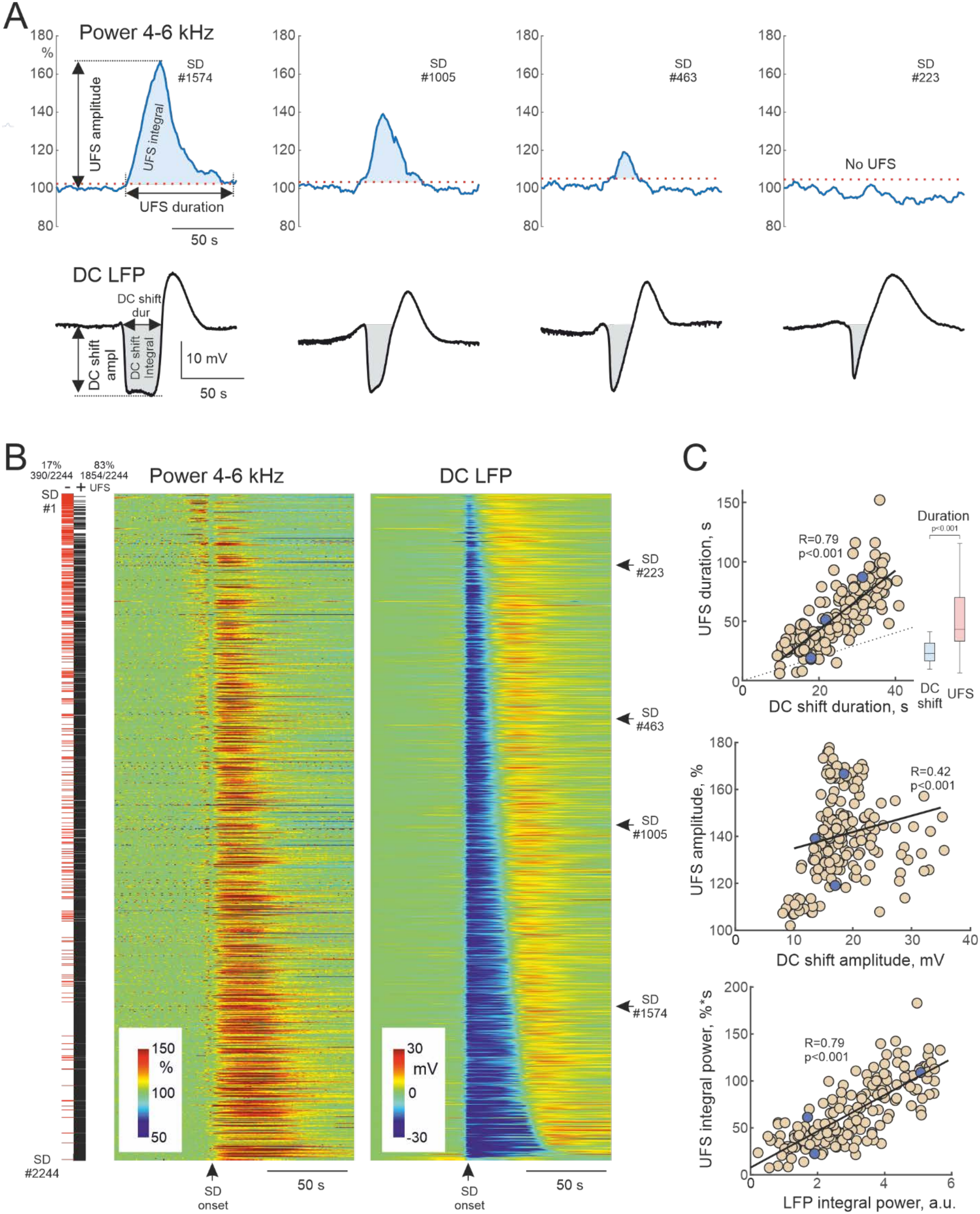
UFS magnitude depends on the DC-shift. A) Examples of LFP 4-6 kHz power traces and the corresponding DC LFP for four SDs from an SD cluster. B) Raster plot of LFP power at 4-6 kHz (left) and the corresponding DC shift (right) for all recorded SDs, ordered by DC shift duration. Time 0 = SD onset. The left panel shows the distribution of SDs without UFS (red tick) and those accompanied by UFS (black tick). Pooled data from 2244 recordings of 196 SDs at different cortical depths in 11 rats. C) From top to bottom: relationships between UFS and DC shift durations, amplitudes, and integrals in one animal and the corresponding correlation coefficients (Spearman’s R, n=218 recordings of 23 SDs). Boxplots show the comparison between UFS and DC shift durations (Wilcoxon signed rank test, p<0.001).

### UFS follows the SD propagation

Vertical SD propagation profile is characterized by first recruitment of the superficial cortical layers followed by slow SD spread through the entire cortical column, as well as by partial SD phenotype with the SDs restricted to the superficial cortex, which is most frequently observed during recurrent SDs in clusters ^30, 43^. We found that UFS reliably follows the SD propagation across the cortical depth as illustrated by example SDs recorded through entire cortical depth using 16 channel silicon probe (Fig. 3A). During full SDs, UFS was present at all cortical depths (Fig. 3A, left traces), whereas during partial superficial SDs, UFS was observed only in the cortical layers recruited by SD, where DC shift were present, and no UFS was observed in the cortical layers where SD failed to propagate (Fig. 3A middle and right traces, and Fig. 3B). This is further illustrated by example traces of full band local potential recordings from superficial and deep cortical layers and corresponding UFS power during superficial partial SD (Fig. 3B). Along with these observations, the total UFS power within the SD time window (50 s) was higher by 9.6 [3.5, 23.2] % in the layers recruited by SD compared with baseline, whereas in the no-SD channels the change was 0.5 [−0.5, 1.7] %. (p<0.001, 2244 recordings, 196 SDs, n=11 rats, Fig. 3C).

**Figure 3.**
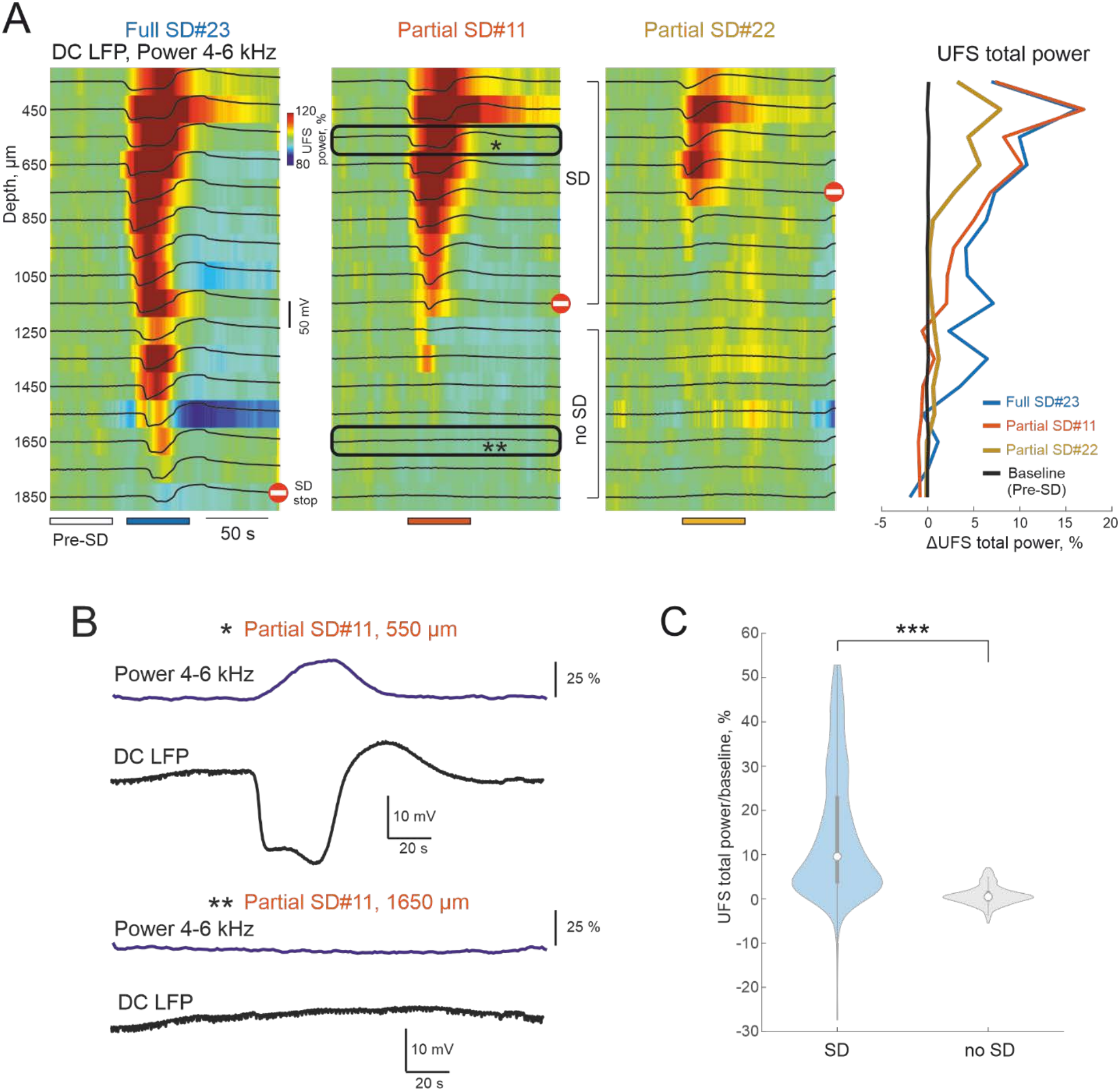
UFSs during partial SDs. **A)** Example traces of full-band recordings at different depths of the somatosensory cortex using a silicon probe (black traces) overlaid on a color-coded 4–6 kHz power map during a full SD that invaded the entire cortical depth (left), and during two partial superficial SDs stopping at different depths (middle and right). The deepest channel with SD is designated as the SD stop depth. Panel on the right: Corresponding depth profiles of the change in the UFS (4–6 kHz) total power within a 50-s-long time window centered on SD (indicated by the corresponding colored horizontal lines in panel A; black – pre-SD period, blue – full SD, red and yellow – partial SDs). B) Example traces of full-band LFP and corresponding 4–6 kHz power in L2/3 (550 µm depth) and L5/6 (1650 µm depth) during SD#11 stopping at a cortical depth of 1150 µm. C) UFS total power within a time window of SD (50 s) normalized to control levels at channels exhibiting DC shifts (SD) and not exhibiting DC shifts (no SD). A–B: example SDs from the high-potassium-induced SD cluster in one animal; C: pooled data from 2244 (SD) and 853 (no SD) recordings of 196 SDs in 11 rats.

### UFS during isoelectric SDs

Isoelectric SDs occurring at the background of depressed activity are most challenging for SD detection as they do not exhibit spreading depression of the ongoing activity, which is one of main SD features implemented in SD detectors. Isoelectric SD phenotype is frequently observed during SDs occurring in clusters at short inter-SD intervals, during which the ongoing activity fails to recover. A typical example of such SD cluster is shown in Figure 4A. While he first SD was associated with a nearly complete depression of AC activity from the control levels, subsequent SDs arising at short delays of 2–5 minutes occurred at background of depressed AC activity, unrecovered from preceding SD, as also indicated on the AC power plot below (Fig. 4A). However, all three SDs were associated with robust UFSs (Fig. 4A, bottom). We further explored the dependence of UFS on the AC power depression level before each SD. In this aim, SDs were sorted in two categories, with pre-SD AC power attaining ≥ 20% (normal SDs), and <20% (isoelectric SDs) of the control AC power values prior to the first SD in the cluster (Fig. 4B, left panel). No correlation was found between UFS amplitude and pre-SD AC power (R=0.01, p>0.05, Fig. 4B, middle panel). However, UFS amplitudes were slightly smaller in the isoelectric compared to normal SD groups (p<0.001) (Fig. 4B, right panel). As shown on Fig.4C, SD onset-triggered average ultra-fast power showed prominent increase during isoelectric SDs, which were associated with low pre-SD AC-power activity and did not display any further AC depression during SDs, although its amplitude was smaller than in the case of normal SDs.

**Figure 4.**
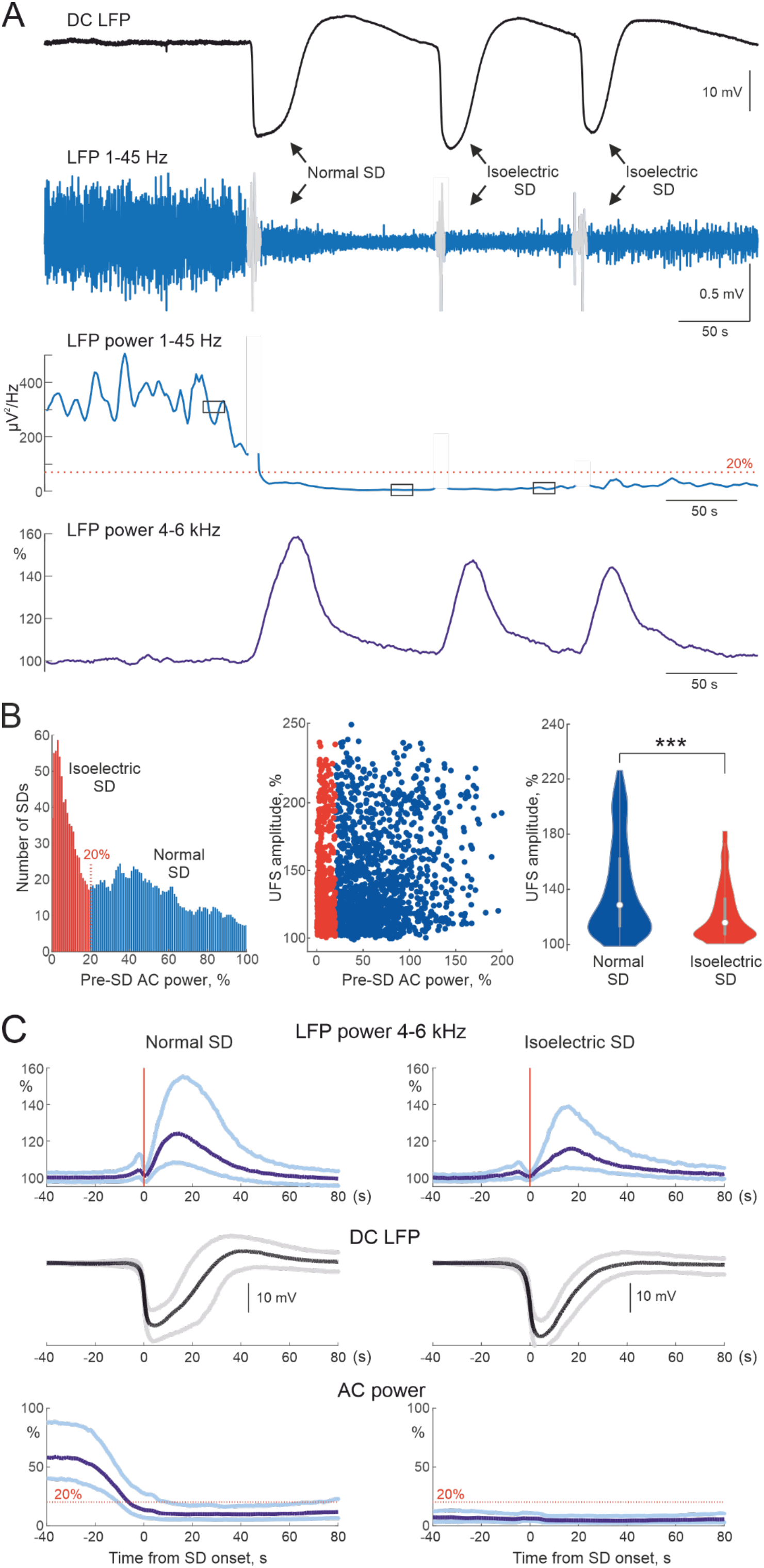
UFSs during isoelectric SDs. A) Top, full band local field potential recordings (L5, S1 cortex) of a cluster of three SDs induced by distal high-potassium application, occurring at very short inter-SD intervals. Below, corresponding AC bandpass (1-45Hz) filtered trace, instantaneous AC power and normalized power in ultra-fast frequency range (UFS, 4-6 kHz). Note that depressed AC activity fails to recover prior to the second and third SD, but UFS is prominent during all three SDs. B) Left panel: histogram (group data, n=11 animals) showing the distribution of pre-SD AC power over the 0-100% range (% of the control activity level before the first SD in each animal). Middle panel: plot of the relationship between UFS power (4-6 kHz) and pre-SD AC power (0.5-45 Hz), correlation coefficient R=0.01; p>0.05; Colors correspond to the level of pre-SD AC power (red <20% of control level (isoelectric SDs), blue – greater than or equal to 20% (normal SDs); n=2244 recordings of 196 SDs from 11 animals. Right panel: violin plots showing group data on UFS power amplitude for two levels of pre-SD AC power (≥20% (blue) and <20% (red)). Statistical comparisons were performed using a hierarchical linear mixed-effects model. C) LFP power, DC LFP, and AC power of normal SDs (left panels; pre-SD power level ≥20%) and isoelectric SDs (right panels; pre-SD power level <20%). Group data are presented as median, Q1, Q3 (n=11 animals).

## Discussion

The main goal of the present study was to characterize changes in electrical activity during SD in the ultra-fast frequency range above 1 kHz, a domain largely unexplored in the context of SD and situated well above all known forms of electrophysiological activity. Our principal finding is that SDs are characterized by a prominent increase in extracellular potential signal power in the ultra-fast (4-8 kHz) frequency domain, which we propose to term the Ultra-Fast Signal, UFS. This discovery adds a previously unrecognized electrophysiological signature to the established hallmarks of SD, complementing the classical negative DC shift and the depression of EEG activity in conventional AC-frequency bands.

### Features of SD – related UFS

Several key features distinguish UFS from previously described SD-associated electrophysiological phenomena. First, UFS occurs in striking counterpoint to the depression of electrical activity at frequencies below 1 kHz, creating a dichotomy in the power spectrum at approximately 1 kHz (Fig. 1B). While delta, theta, alpha, beta, gamma and MUA-related fast activities were all suppressed during the DC shift, reflecting depolarization block and suppression of synaptic and network-driven activities, the ultra-fast power was paradoxically enhanced. This spectral dissociation suggests that UFS generation operates through mechanisms distinct from those underlying conventional neuronal network oscillations. Second, UFS exhibited tight temporal coupling with the DC shift, though with a characteristic delay of the UFS peak from the DC shift maximum by approximately 10 seconds, close to the repolarization phase, and nearly two-fold longer UFS duration compared to the negative DC-shift duration.

This temporal relationship is particularly informative for mechanistic considerations, as it suggests that UFS generation is not merely linked to the negative DC shifts. Third, UFS magnitude and duration correlated with DC shift parameters. While both amplitude and duration correlations were observed, the relationship between UFS duration and DC shift duration was notably stronger than that between UFS magnitude and DC shift amplitude. Also, the integral of UFS power showed strong correlation with the negative DC shift integral, suggesting that total charge transfer or ionic flux during SD may be the primary determinant of UFS magnitude. This correlation was maintained across different animals, different SDs within clusters, and at different cortical depths, indicating that UFS is a robust and reliable correlate of SD. Fourth, UFS followed the spatial propagation of SD. During full SDs invading the entire cortical depth, UFS were present at all recorded laminar positions. In contrast, during partial superficial SDs, which were characterized by SD restricted to superficial cortical layers, UFS was confined to the layers recruited by SD. In layers where SD failed to propagate, no UFS was observed, and ultra-fast power remained at baseline levels. Together, these observations suggest that UFS is ultimately linked to SD, and its magnitude correlates with the SD-related DC shift.

### UFS mechanisms

The mechanisms underlying UFS generation remain unknown, but several hypotheses merit consideration based on the biophysical processes known to occur during SD. The first hypothesis implies that UFS represents “ionic noise” generated by transmembrane ionic currents during SD. Indeed, despite severe perturbation of ionic gradients during SD, driving forces acting on ions are not fully eliminated ^18^. The resulting transmembrane ion flow through voltage-gated channels, calcium-activated channels, ligand-gated receptors (primarily glutamate and GABA receptors), and electrogenic pumps could generate ultrahigh-frequency fluctuations in the extracellular potential. In addition to transmembrane currents, the extracellular DC shift creates driving force for ionic currents between SD-invaded and non-invaded cortical regions, which may further contribute to ionic noise. The second hypothesis proposes that UFS represents thermal (Johnson-Nyquist) noise resulting from cytotoxic edema associated with shrinkage of the extracellular space and increased electrical tissue resistance during SD. Indeed, SD is accompanied by intracellular water translocation from the extracellular space, causing cytotoxic edema and a significant increase in electrical tissue resistivity ^22, 23, 25^. Thermal noise voltage is proportional to the square root of resistance and temperature according to the Johnson-Nyquist equation: V_noise = √(4kTRe[Z(f)]Δf), where k is Boltzmann’s constant, T is temperature, Re[Z(f)] is a real part of the complex impedance, and Δf is bandwidth. During SD, the increase in tissue resistance due to extracellular space shrinkage could amplify thermal noise across all frequencies, including the ultra-fast range. This mechanism would be expected to produce irregular, broadband noise without a predominant frequency-precisely the characteristics we observed for UFS. A third hypothesis that UFS represents spectral leakage from neuronal spikes during the pre-SD excitation phase can be largely ruled out based on our observations. Indeed, the pre-SD excitation phase, characterized by increased neuronal firing with a spectral leakage to ultra-fast range, clearly preceded SD (Fig. 1A,C). Moreover, a distinct dip in ultra-fast power was visible at the SD onset, both in individual (Fig. 2B) and averaged SD traces (Fig. 1C), separating the spectral leakage resulting from pre-SD spike-related high-frequency activity from the subsequent UFS. This temporal dissociation and the fact that MUA is completely suppressed during SD indicate that UFS is not merely a continuation of pre-SD spiking activity. On a technical note, increase in background noise during SD should be taken into account during spike detection from extracellular recordings; in this aim, we implemented the dynamic spike threshold measurement procedure ^30, 42, 43, 45, 46^. It is plausible that multiple mechanisms contribute to UFS generation, with their relative contributions varying across different phases of SD. For the ionic noise contributions, during the initial depolarization phase, transmembrane ionic currents through activated channels may predominate. During the plateau phase, sustained ionic flux through pumps and channels, combined with extracellular current flow between SD-invaded and non-invaded regions, may contribute. During repolarization, when the UFS peak occurs, electrogenic pump activity and resolution of cytotoxic edema may be particularly important. For the thermal noise contributions, these should follow the changes in electrical resistance of the tissue and underlying them cytotoxic edema and shrinkage of the extracellular space ^22–25^. Future studies employing pharmacological manipulations and simultaneous impedance measurements will be necessary to dissect these mechanisms.

### Comparison with Other High-Frequency Phenomena

It is important to distinguish UFS from other ultrahigh-frequency electrophysiological phenomena. Short-living UFOs withing 2-8 kHz range were reported in a form of spindle like, narrow-band oscillations and sharp-onset, rapidly decaying bursts in epilepsy patients, and are thought to reflect pathological electrophysiological phenomena characteristic of epileptic tissue ^41, 44^. In contrast, UFS during SD lacks a predominant frequency, and is irregular in nature - characteristics that distinguish it from oscillatory phenomena. The term “ultra-fast signal” rather than “ultra-fast oscillation” is therefore deliberate and appropriate. Oscillations imply regular, periodic fluctuations with a defined frequency, whereas UFS represents broadband, irregular power increases without a dominant frequency. This distinction is not merely semantic but reflects fundamentally different underlying mechanisms - oscillations arise from synchronized network activity, whereas UFS likely reflects stochastic processes such as ionic noise or thermal fluctuations.

### Clinical Translation and Implications

When considering the clinical translation of these findings, several important points warrant attention. First, present findings were obtained using intracortical microelectrodes, which may be particularly relevant for recordings from patients using implanted microelectrodes, such as silicon-based microelectrode Utah arrays, and microwire bundles like the Behnke-Fried array, which are typically used in patients undergoing epilepsy monitoring or deep brain stimulation surgery ^47, 48^. This may also include a population of tetraplegic patients treated with Brain-Machine Interface (BMI) applications with microelectrode recordings ^49, 50^. In the future studies, it yet will be important to verify whether UFSs are present during SDs during intracortical macroelectrode recordings or recordings using ECoG electrodes from the cortical surface. Second, UFS recordings demand high frequency bandpass (∼10kHz) and high sampling rates (∼30 kHz), which pose challenges for long-term monitoring in patients due to data storage and processing requirements. In this regard, the UFS signal, which develops on a relatively slow time scale (seconds to tens of seconds), could be converted online to UFS power, which can then be sampled at regular rate of ∼100 Hz. Optionally, peri-SD original fragments could be stored at the original high sampling rate for detailed offline analysis. Such a strategy would make UFS monitoring feasible in clinical settings with limited computational resources. Finally, while UFSs were identified here during SDs in the high-potassium model in the healthy tissue, it remains to be verified whether SDs are associated with UFSs in pathological conditions in animal models and in patients. These include various pathologies characterized by SDs, such as brain ischemia, traumatic brain injury, subarachnoid hemorrhage, epilepsy, migraine, and brain cancer. Each of these conditions may present with distinct SD phenotypes - including isoelectric SDs, partial SDs, and SD clusters - and it will be important to determine whether UFS is a universal feature of SD or whether its presence and characteristics vary across pathologies. Given the heterogeneity of SD mechanisms across different disease states, systematic investigation in clinically relevant models will be essential.

### Conclusion

In conclusion, using high-potassium SDs in the rat cerebral cortex, we identified a previously unknown feature of SDs - the Ultra-Fast Signal (UFS). We found that UFS correlates with the magnitude and duration of DC shifts during SD, exhibits slightly delayed dynamics relative to DC shifts, follows the spatial propagation of SD across cortical layers. UFS remains prominent during isoelectric SDs occurring against a background of already suppressed AC activity, when no further depression of conventional AC power can be detected. While the underlying mechanisms of UFS remain largely elusive, with both ionic noise from transmembrane currents and thermal noise from cytotoxic edema representing plausible hypotheses, we propose that UFS can be used as a reliable SD marker in algorithms for SD detection. The dichotomy in the power spectrum at ∼1 kHz - with depression of conventional activity and enhancement of ultra-fast power - represents a fundamental and previously unrecognized feature of SD pathophysiology. Future studies should focus on elucidating the mechanisms of UFS generation, validating its presence across different SD pathologies, and developing practical algorithms for UFS-based SD detection in clinical settings.

## Author contributions

Conceptualization: AN, RK; Methodology: DV, AN, RK; Investigation: DV, BM, KT, GZ, EK, AE, AN, RK; Visualization: AN; Funding acquisition: AN, DV; Project administration: RK, AN; Supervision: RK, AN; Writing – original draft: RK, AN; Writing – review & editing: DV, BM, KT, GZ, EK, AE, AN, RK.

## References

1. Leao AAP. Spreading depression of activity in the cerebral cortex. Journal of Neurophysiology 1944; 7: 359–390.

2. Leao AAP. Further Observations on the Spreading Depression of Activity in the Cerebral Cortex. Journal of Neurophysiology 1947; 10: 409–414.

3. Pietrobon D and Moskowitz MA. Chaos and commotion in the wake of cortical spreading depression and spreading depolarizations. Nat Rev Neurosci 2014; 15: 379–393.

4. Dreier JP. The role of spreading depression, spreading depolarization and spreading ischemia in neurological disease. Nat Med 2011; 17: 439–447.

5. Ayata C and Lauritzen M. Spreading Depression, Spreading Depolarizations, and the Cerebral Vasculature. Physiol Rev 2015; 95: 953–993. DOI: 95/3/953 [pii];10.1152/physrev.00027.2014 [doi].

6. Somjen GG. Mechanisms of spreading depression and hypoxic spreading depression-like depolarization. Physiol Rev 2001; 81: 1065–1096.

7. Andrew RD, Hartings JA, Ayata C, et al. The Critical Role of Spreading Depolarizations in Early Brain Injury: Consensus and Contention. Neurocrit Care 2022.

8. Dreier JP and Reiffurth C. The stroke-migraine depolarization continuum. Neuron 2015; 86: 902–922.

9. Hartings JA, Shuttleworth CW, Kirov SA, et al. The continuum of spreading depolarizations in acute cortical lesion development: Examining Leao’s legacy. J Cereb Blood Flow Metab 2017; 37: 1571–1594.

10. Lauritzen M, Dreier JP, Fabricius M, et al. Clinical relevance of cortical spreading depression in neurological disorders: migraine, malignant stroke, subarachnoid and intracranial hemorrhage, and traumatic brain injury. J Cereb Blood Flow Metab 2011; 31: 17–35.

11. Harriott AM and Ayata C. Spreading depolarization as a therapeutic target in migraine. Nat Rev Neurol 2025; 21: 529–543. 20250814. DOI: 10.1038/s41582-025-01128-0.

12. Dreier JP, Winkler MKL, Major S, et al. Spreading depolarizations in ischaemia after subarachnoid haemorrhage, a diagnostic phase III study. Brain 2022; 145: 1264–1284.

13. Hartings JA, Andaluz N, Bullock MR, et al. Prognostic Value of Spreading Depolarizations in Patients With Severe Traumatic Brain Injury. JAMA Neurol 2020; 77: 489–499. DOI: 10.1001/jamaneurol.2019.4476.

14. Pensato U, Ospel JM, Lemale CL, et al. Spreading depolarization: A wave that precedes and drives cerebral ischemic cell death-Target for neuroprotection. J Cereb Blood Flow Metab 2026; 46: 1759–1781. 20260321. DOI: 10.1177/0271678X261417186.

15. Luckl J, Lemale CL, Kola V, et al. The negative ultraslow potential, electrophysiological correlate of infarction in the human cortex. Brain 2018; 141: 1734–1752.

16. Ferrari MD, Goadsby PJ, Burstein R, et al. Migraine. Nat Rev Dis Primers 2022; 8: 2.

17. Mestre H, Du T, Sweeney AM, et al. Cerebrospinal fluid influx drives acute ischemic tissue swelling. Science 2020; 367.

18. Herreras O and Makarova J. Mechanisms of the negative potential associated with Leao’s spreading depolarization: A history of brain electrogenesis. J Cereb Blood Flow Metab 2020; 40: 1934–1952. DOI: 10.1177_0271678X20935998 [pii];10.1177/0271678X20935998 [doi].

19. Wang YY, Fisker J, Mishra L, et al. Haemorrhage, hypercoagulability and ischaemia: Evolution of brain injury after aneurysmal subarachnoid haemorrhage. Journal of Cerebral Blood Flow and Metabolism 2026: 20. Review; Early Access. DOI: 10.1177/0271678x261474706.

20. Dreier JP, Fabricius M, Ayata C, et al. Recording, analysis, and interpretation of spreading depolarizations in neurointensive care: Review and recommendations of the COSBID research group. J Cereb Blood Flow Metab 2017; 37: 1595–1625.

21. Dreier JP, Lemale CL, Kola V, et al. Spreading depolarization is not an epiphenomenon but the principal mechanism of the cytotoxic edema in various gray matter structures of the brain during stroke. Neuropharmacology 2018; 134: 189–207.

22. Jing J, Aitken PG and Somjen GG. Interstitial volume changes during spreading depression (SD) and SD-like hypoxic depolarization in hippocampal tissue slices. J Neurophysiol 1994; 71: 2548–2551.

23. Ochs S and Van Harreveld A. Cerebral impedance changes after circulatory arrest. Am J Physiol 1956; 187: 180–192. DOI: 10.1152/ajplegacy.1956.187.1.180.

24. Van Harreveld A and Ochs S. Electrical and vascular concomitants of spreading depression. Am J Physiol 1957; 189: 159–166. DOI: 10.1152/ajplegacy.1957.189.1.159.

25. Makarova J, Gomez-Galan M and Herreras O. Variations in tissue resistivity and in the extension of activated neuron domains shape the voltage signal during spreading depression in the CA1 in vivo. Eur J Neurosci 2008; 27: 444–456.

26. Juzekaeva E, Gainutdinov A, Mukhtarov M, et al. Dynamics of the Hypoxia-Induced Tissue Edema in the Rat Barrel Cortex in vitro. Front Cell Neurosci 2018; 12: 502.

27. Kager H, Wadman WJ and Somjen GG. Conditions for the triggering of spreading depression studied with computer simulations. J Neurophysiol 2002; 88: 2700–2712. DOI: 10.1152/jn.00237.2002.

28. Duan W, Xu Z, Deng S, et al. Depolarization block paradoxically drives surges of neurotransmitter release during seizure activity. Epilepsia 2026; 67: 4393–4407. 20260511. DOI: 10.1002/epi.70280.

29. Rossi DJ, Oshima T and Attwell D. Glutamate release in severe brain ischaemia is mainly by reversed uptake. Nature 2000; 403: 316–321.

30. Nasretdinov A, Vinokurova D, Lemale CL, et al. Diversity of cortical activity changes beyond depression during Spreading Depolarizations. Nat Commun 2023; 14: 7729. 20231125. DOI: 10.1038/s41467-023-43509-3.

31. Dijkhuizen RM, Beekwilder JP, van der Worp HB, et al. Correlation between tissue depolarizations and damage in focal ischemic rat brain. Brain Research 1999; 840: 194–205.

32. Hartings JA, Tortella FC and Rolli ML. AC electrocorticographic correlates of peri-infarct depolarizations during transient focal ischemia and reperfusion. J Cereb Blood Flow Metab 2006; 26: 696–707.

33. Oliveira-Ferreira AI, Milakara D, Alam M, et al. Experimental and preliminary clinical evidence of an ischemic zone with prolonged negative DC shifts surrounded by a normally perfused tissue belt with persistent electrocorticographic depression. J Cereb Blood Flow Metab 2010; 30: 1504–1519.

34. Grafstein B. Mechanism of spreading cortical depression. J Neurophysiol 1956; 19: 154–171.

35. Canals S, Makarova I, Lopez-Aguado L, et al. Longitudinal depolarization gradients along the somatodendritic axis of CA1 pyramidal cells: a novel feature of spreading depression. J Neurophysiol 2005; 94: 943–951.

36. Bragin A, Penttonen M and Buzsaki G. Termination of epileptic afterdischarge in the hippocampus. J Neurosci 1997; 17: 2567–2579.

37. Herreras O, Largo C, Ibarz JM, et al. Role of neuronal synchronizing mechanisms in the propagation of spreading depression in the in vivo hippocampus. J Neurosci 1994; 14: 7087–7098.

38. Dzhala V, Khalilov I, Ben Ari Y, et al. Neuronal mechanisms of the anoxia-induced network oscillations in the rat hippocampus in vitro. J Physiol 2001; 536: 521–531.

39. Munoz-Martinez EJ. Facilitation of cortical cell activity during spreading depression. J Neurobiol 1970; 2: 47–60.

40. Buzsaki G and Draguhn A. Neuronal oscillations in cortical networks. Science 2004; 304: 1926–1929.

41. Brazdil M, Travnicek V, Curot J, et al. Ultrafast oscillations in the human brain and their functional significance. Epilepsia 2026; 67: 4745–4757. 20260627. DOI: 10.1002/epi.70324.

42. Nasretdinov A, Evstifeev A, Vinokurova D, et al. Full-Band EEG Recordings Using Hybrid AC/DC-Divider Filters. eNeuro 2021; 8.

43. Nasretdinov A, Lotfullina N, Vinokurova D, et al. Direct Current Coupled Recordings of Cortical Spreading Depression Using Silicone Probes. Front Cell Neurosci 2017; 11: 408.

44. Brázdil M, Pail M, Halámek J, et al. Very high-frequency oscillations: Novel biomarkers of the epileptogenic zone. Ann Neurol 2017; 82: 299–310. DOI: 10.1002/ana.25006.

45. Vinokurova D, Mingazov B, Burkhanova-Zakirova G, et al. Action Potential Dynamics During Spreading Depolarization. Cells 2026; 15 20260328. DOI: 10.3390/cells15070602.

46. Vinokurova D, Mingazov B, Zakirova G, et al. Spatiotemporal dynamics of direct cortical response depression during spreading depolarizations. J Cereb Blood Flow Metab 2026: 271678x261462782. 20260615. DOI: 10.1177/0271678x261462782.

47. Merricks EM and Schevon CA. Human Single-Neuron Recordings in Epilepsy. In: Noebels JL, Avoli M, Rogawski MA, et al. (eds) Jasper’s Basic Mechanisms of the Epilepsies. 5th ed. New York, 2024, pp.325–350.

48. Mitlasoczki B, Gutierrez Gomez A, Kamali M, et al. Hippocampal spreading depolarization as a driver of postictal ambulation. Sci Transl Med 2025; 17: eadv3260. 20250917. DOI: 10.1126/scitranslmed.adv3260.

49. Hahn NV, Stein E, Consortium B, et al. Long-term performance of intracortical microelectrode arrays in 14 BrainGate clinical trial participants. medRxiv 2025: 2025.2007.2002.25330310. DOI: 10.1101/2025.07.02.25330310.

50. Simeral JD, Kim SP, Black MJ, et al. Neural control of cursor trajectory and click by a human with tetraplegia 1000 days after implant of an intracortical microelectrode array. J Neural Eng 2011; 8: 025027.20110324. DOI: 10.1088/1741-2560/8/2/025027.

